# Reassessment of OMA1-Dependent DELE1 Cleavage during the Mitochondrial Stress Response

**DOI:** 10.64898/2026.12.08.772322

**Authors:** Wenhui Wei, Emily Barrios Garcia, Helen Huynh, Yiqi Huang, Siqi Ren, Asa B. Gustafsson, Sylvia M. Evans, Xi Fang

**Affiliations:** Department of Medicine, University of California San Diego, La Jolla, California, USA; Department of Pharmacology, University of California San Diego, La Jolla, California, USA; Skaggs School of Pharmacy and Pharmaceutical Sciences, University of California San Diego, La Jolla, California, USA

**Author notes:** Current address: Gladstone Institutes, San Francisco, CA 94158, USA. Correspondence to Xi Fang, PhD, Department of Medicine, University of California San Diego, 9500 Gilman Dr., Mail Code 0613-C, La Jolla, CA 92093.

**Keywords:** DELE1, OMA1, Integrated stress response, Mitochondrial stress

## Abstract

Two decades following identification of activators of the integrated stress response (ISR), mitochondrial stress was recently identified as a new ISR trigger (mitoISR). The current model is that the mitochondrial stress-activated protease OMA1 cleaves full-length DELE1 into a short isoform (DELE1-S) that translocates to the cytosol and activates mitoISR. While DELE1-S abundance has become a readout of mitoISR, and modulating OMA1-mediated DELE1-S production is pursued as a therapeutic goal to target mitoISR, *in vivo* evidence supporting this mechanism is limited. Here, using DELE1-ALFA knock-in mice that express ALFA-tagged endogenous DELE1, we found that mitoISR activation does not correlate with increased DELE1-S. Instead, a previously undescribed, smaller isoform, termed DELE1-XS, appeared during mitoISR and localized mainly to the cytosol. Deletion of OMA1 abolished DELE1-XS, but not DELE1-S. These findings refine the current model of DELE1 regulation and indicate that attention should shift from DELE1-S to DELE1-XS when evaluating or targeting mitoISR.

**Highlights:**

- A previously undescribed mitoISR-specific isoform of DELE1 was discovered, shorter than DELE1-S, termed DELE1-XS.
- Appearance of DELE1-XS, but not increases in DELE1-S, correlate with mitoISR activation.
- Loss of OMA1 does not affect the amount of DELE1-S, but results in loss of DELE1-XS, reducing the extent of mitoISR

## Introduction

Mitochondria-nuclear communication is essential for maintaining cellular homeostasis and ensuring an effective response to stress^1^. The integrated stress response (ISR)-driven transcriptional program has recently emerged as a signature of mitochondrial stress^2–13^. Genetic studies established that heme-regulated inhibitor (HRI) specifically drives ISR activation during mitochondrial stress, independent of other ISR stressors^10–12^. As a newly defined branch of the ISR, the mitochondrial stress-triggered ISR is termed the mitochondrial ISR (mitoISR). In 2020, groundbreaking work by two independent groups identified DAP3-binding cell death enhancer 1 (DELE1) as a novel mitochondrial protein that specifically mediates HRI-driven mitoISR^10,11^. Subsequent *in vivo* studies further demonstrated that deletion of DELE1 abolished mitoISR activation in mouse models of mitochondrial cardiomyopathy^8,13,14^. A mechanism was proposed in which mitochondrial stress triggers cleavage of DELE1 by the mitochondrial protease OMA1 (overlapping with the m-AAA protease 1), producing the DELE1 short isoform (DELE1-S), which translocates to the cytosol, activates HRI, and thereby initiates mitoISR^10,11^. This model was supported by observations in cultured cells expressing mClover^10^ – or haemagglutinin (HA)^11^ –tagged DELE1, in which mitochondrial stress increased DELE1-S abundance while reducing full-length DELE1 (also called the DELE1 long isoform, DELE1-L), and OMA1 knockdown abolished DELE1-S production.

This discovery has had a substantial impact on the field and is widely cited in review articles as a dogma of the mitochondrial stress response^15–32^. The production of DELE1-S has consequently been used as a readout of mitoISR activation, and its abundance has been thought to correlate with the extent of mitoISR. Moreover, extensive efforts are devoted to investigating the detailed mechanisms of DELE1-S-mediated mitoISR and to enhancing or reducing OMA1-mediated DELE1-S production to modulate mitoISR activation for therapy^6,33–49^. However, in-depth investigation of DELE1-driven mitoISR remains challenging, largely because of the lack of evidence as to how endogenous DELE1 responds to mitochondrial stress, and whether OMA1-mediated DELE1-S production is pathophysiologically relevant *in vivo*. Detecting endogenous DELE1 protein *in vivo* has been technically difficult because currently available commercial DELE1 antibodies fail to specifically detect DELE1^10^, and several attempts to generate custom DELE1 antibodies have also failed. In this study, we generated a DELE1-ALFA knock-in mouse model that expresses endogenous DELE1 fused to a C-terminal ALFA tag. ALFA is a newly developed 15-amino-acid epitope tag that forms a small, stable α-helix and can be specifically detected by a nanobody (NbALFA) with low-picomolar affinity^50^. Surprisingly, our results from *in vivo* and *in vitro* models of mitochondrial stress reveal that protein levels of the previously reported DELE1-S do not consistently correlate with mitoISR activation or with the presence of OMA1. Our findings differ from the published model^10,11^, in which DELE1-S increases during mitoISR activation, prompting us to reinvestigate how endogenous DELE1 responds to mitochondrial stress. We identified a novel mitoISR-specific isoform of DELE1, smaller than the known DELE-S, and termed it the “extra short” isoform (DELE1-XS). We further demonstrated that production of this mitoISR-specific DELE1-XS isoform depends on OMA1. Our findings revise the current model of how DELE1 behaves during mitoISR and provide a more accurate direction for future studies on detecting and targeting DELE1-XS, the mitoISR-responsive DELE1 isoform.

## Results

Detecting endogenous DELE1 protein *in vivo* is critical for investigating how DELE1 responds to mitochondrial stress under disease conditions. To examine endogenous DELE1 in the heart, a tissue that is rich in mitochondria and sensitive to mitochondrial stress, we tested most, if not all, commercially available DELE1 antibodies. Consistent with published results showing that commercial DELE1 antibodies fail to detect DELE1 protein in cultured cells^10^, none of these antibodies detected endogenous DELE1 in mouse cardiac tissue or cultured neonatal cardiomyocytes (Fig S1A). To overcome this technical difficulty, we generated a novel DELE1-ALFA knock-in mouse model, in which the coding sequence for an ALFA tag was inserted at the C-terminus of DELE1, so that the endogenous DELE1 protein is expressed with a C-terminal ALFA tag (Fig 1A). We did not observe any overt phenotypes in DELE1-ALFA knock-in mice. Western blot analysis across multiple tissues detected DELE1-L and DELE1-S at the expected molecular weights, with higher abundance in the heart than in skeletal muscle, liver, brain, and lung (Fig. 1B). ALFA-tagged DELE1 protein levels in the hearts of homozygous mice were approximately two-fold higher than that observed in heterozygous mice, reflecting allele dosage-dependent protein expression (Fig. 1C). Notably, at baseline, DELE1-S was more abundant than DELE1-L in all examined tissues (Figs. 1B-C, S1B), in contrast to previous reports of higher DELE1-L under baseline conditions^10,11^. We further examined the distribution of endogenous DELE1 in mitochondrial and cytosolic fractions. In contrast to previous reports suggesting that DELE1-S localizes specifically to the cytosol, we found DELE1-S in both the cytosolic and mitochondrial fractions, and the ratio of DELE1-L to DELE1-S was similar in total lysates and in the cytosolic and mitochondrial fractions of cardiac tissue under baseline condition (Figs. 1D and S1B). To determine the submitochondrial localization of DELE1 under basal conditions, we examined the accessibility of DELE1 to proteinase K in intact mitochondria, in mitochondria with the outer mitochondrial membrane (OMM) disrupted by osmotic swelling, and in fully permeabilized mitochondria. Our results revealed that DELE1 remained protected from externally added proteinase K in intact mitochondria. However, approximately 50% of DELE1 became accessible to proteinase K after osmotic disruption of the OMM, and all DELE1 was digested after full permeabilization (Figs. 1E and S1C). These results suggest that, at baseline, cardiac DELE1 is located in the mitochondrial matrix and in the intermembrane space.

**Figure 1.**
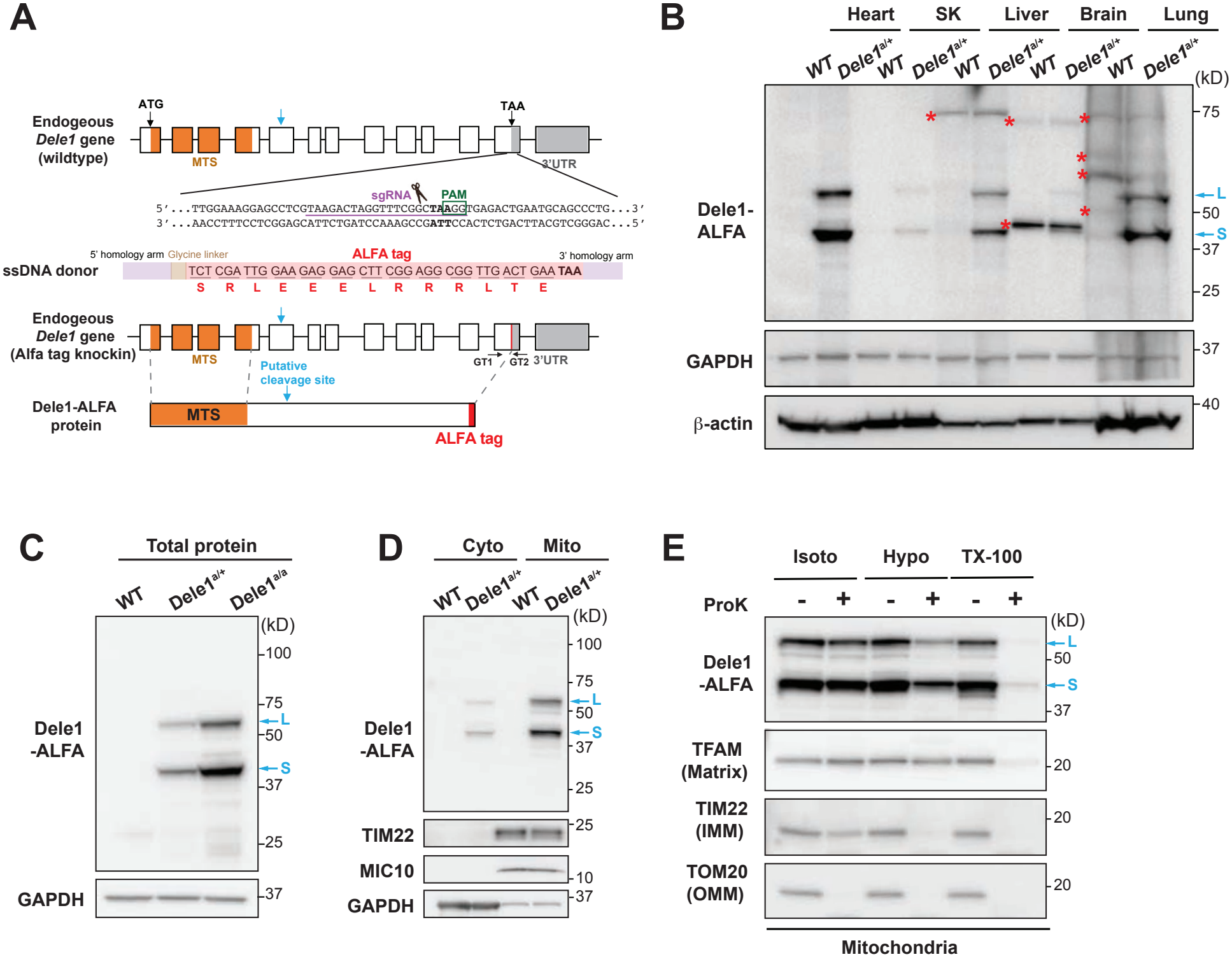
Generation and validation of a knock-in mouse model expressing the endogenous C-terminal ALFA-tagged DELE1. **(A)** Scheme depicting the generation of DELE1-ALFA tagged knock-in mouse model using CRISPR/Cas9 technology. Endogenous *Dele1* wild-type gene shown with the mitochondrial targeting sequence (MTS) at N-terminus and stop codon (TAA) at C-terminus. Single-stranded DNA (ssDNA) donor template inserts the coding sequence of a glycine linker and a 13 amino acid ALFA tag at the last codon of *Dele1*. The previously published putative OMA1 cleavage site is indicated by the blue arrow. Genotyping (GT) primers are labeled as GT1 and GT2. **(B)** Immunoblots showing endogenous ALFA-tagged DELE1 expression in heart, skeleton muscle (SK), liver, brain, and lung from *Dele1*^a/+^ mice. GAPDH and β-actin serve as loading controls. **(C)** Representative immunoblots of heart lysates from wild-type (WT), heterozygous (*Dele1*^a/+^), homozygous (*Dele1*^a/a^) knockin mice. The long (L) and short (S) forms of DELE1-ALFA are indicated by arrows around 50 kDa and 37 kDa, respectively. GAPDH serves as a loading control. **(D)** Representative immunoblots of cytosolic and mitochondrial fractions isolated from the hearts of WT and *Dele1*^a/a^ mice. 20μg of cytosolic protein (3% of total fraction) and 20μg of mitochondrial protein (15% of total fraction) were loaded. TIM22 and MIC10 serve as loading controls of mitochondrial protein. GAPDH serves as a loading control of cytosolic protein. **(E)** Accessibility of proteins to proteinase K (ProK) in mitochondria isolated from *Dele1*^a/+^ mouse hearts in isotonic buffer (Isoto), upon osmotic swelling (hypotonic buffer, hypo) or fully permeabilization in triton-X buffer (TX-100). Mitochondrial matrix-localized TFAM, inner mitochondrial membrane (IMM)-localized TIM22 and outer mitochondrial membrane (IMM)-localized TOM20 serve as controls.

Our DELE1-ALFA knock-in mice provide a valuable model for investigating endogenous DELE1 *in vivo* in disease settings. We crossed DELE1-ALFA knock-in mice with cardiomyocyte-specific *Tafazzin* (*Taz*) knockout (cKO) mice^51^. Taz is a mitochondrial acetyltransferase, critical for cardiolipin remodeling^52^. *Taz* cKO mice display adult mitochondrial cardiomyopathy and recapitulate the cardiomyopathy of Barth syndrome (BTHS), a well-known mitochondrial disease^51^. Our western blot analysis showed that insertion of an ALFA tag at the C-terminus does not affect DELE1 function in mediating mitoISR activation, establishing the fidelity of the DELE1-ALFA knock-in allele for monitoring DELE1 protein during mitoISR (Figs S2A-B). Surprisingly, we did not observe an increase in DELE1-S in *Taz* cKO hearts at 1, 2 and 8 months of age, despite mitoISR activation, as evidenced by elevated ATF4 and phosphorylated eIF2α (Figs 2A and S2C). This result contradicts previous findings of increased DELE1-S abundance during mitoISR^10,11^. Given that previous findings showed DELE1-S accumulating in the cytosol during mitoISR, we examined the cytosolic and mitochondrial distribution of DELE1 protein in hearts of *Taz* cKO mice carrying the DELE-ALFA knockin allele at 2 months of age. As shown in Figure 2B, levels of DELE1-L and DELE1-S in *Taz* cKO hearts were similar to those of Cre-negative DELE1-ALFA control hearts, and we did not observe DELE1-S accumulation in cytosol. Unexpectedly, we observed an additional band distinct from DELE1-S in both the cytosolic and mitochondrial fractions of *Taz* cKO hearts, with the majority in the cytosolic fraction. This band was absent from Cre-negative controls carrying the DELE1-ALFA allele, in which mitoISR is not activated, and from wild-type mice that do not carry the DELE1-ALFA allele, suggesting a previously undescribed DELE1 isoform specific to mitoISR (Fig 2B). This newly observed protein band is smaller than DELE1-S, so we termed it the DELE1 extra short isoform (DELE1-XS). To determine whether DELE1-XS also appears in another model of mitochondrial cardiomyopathy, we crossed DELE1-ALFA knock-in mice with mitochondrial transcription factor A (*Tfam*) mice^3^. *Tfam* cKO mice display fetal-onset mitochondrial cardiomyopathy with elevated mitoISR in cardiomyocytes^3^. *Tfam* cKO hearts showed increased abundance of both DELE1-L and DELE1-S in total lysates compared with controls (Figs 2C and S2D). Interestingly, as in *Taz* cKO hearts, DELE1-XS appeared in the cytosolic fraction of *Tfam* cKO hearts (Fig 2D).

**Figure 2.**
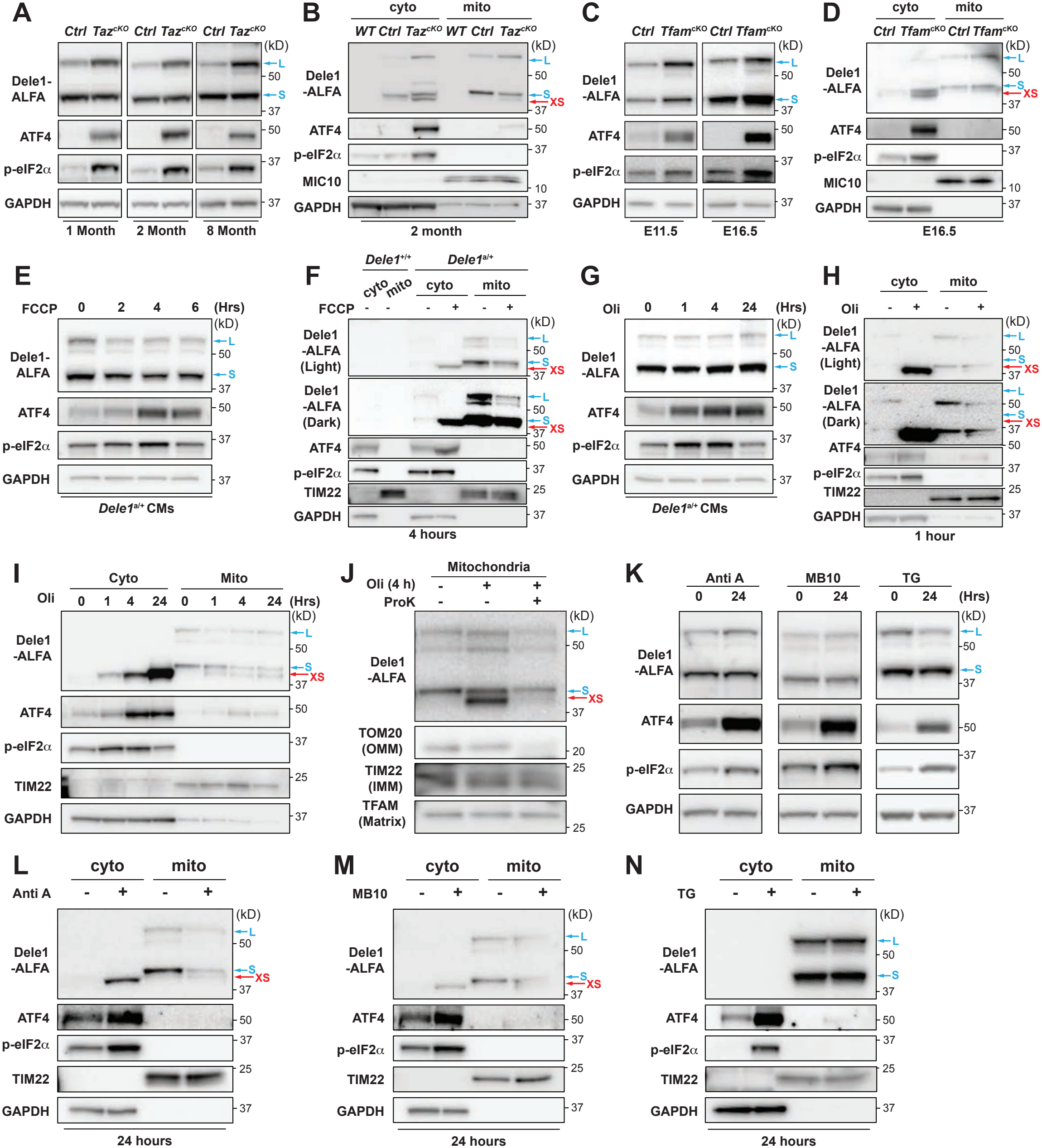
The appearance of a newly identified DELE1 extra short isoform (DELE1-XS), but not the short isoform (DELE1-S), correlates with mitoISR activation. (A-B) Representative immunoblots of total heart lysates (A), cytosolic and mitochondrial fractions (B) from *Dele1*^a/+^; *Taz*^F/Y^; *Xmlc2*-Cre negative control (Ctrl) and *Dele1*^a/+^; *Taz*^F/Y^; *Xmlc2*-Cre positive (Taz^cKO^) mice at 1, 2, and 8 months of age (A) and at 2 months of age (B). For fractionation, 40 μg of cytosolic protein (6% of the total fraction) and 20 μg of mitochondrial protein (15% of the total fraction) were loaded. **(C-D)** Representative immunoblots of total heart lysates (C), cytosolic and mitochondrial fractions (D) from *Dele1*^a/+^; *Tfam*^F/F^; *Myh6*-Cre negative control (Ctrl) and *Dele1*^a/+^; *Tfam*^F/F^; *Myh6*-Cre positive (*Tfam*^cKO^) mice at embryonic day 11.5 (E11.5) and E16.5 (C) and at E16.5 (D). For fractionation, 20 μg of cytosolic protein (10% of the total fraction) and 2 μg of mitochondrial protein (6% of the total fraction) were loaded. **(E-H)** Representative immunoblots of total lysates (E, G) and cytosolic and mitochondrial fractions (F, H) from neonatal cardiomyocytes isolated from *Dele1*^a/+^ mice, treated with carbonyl cyanide-p-trifluoromethoxyphenylhydrazone (FCCP) (E-F) or Oligomycin (Oli) (G-H). Cardiomyocytes isolated from *Dele1*^+/+^ mice were used as a negative control. For fractionation (F, H), 40 μg of cytosolic protein (10% of the total fraction) and 15 μg of mitochondrial protein (25% of the total fraction) were loaded. **(I)** Representative immunoblots of cytosolic and mitochondrial fractions from *Dele1*^a/+^ neonatal cardiomyocytes treated with or without Oli for 0, 1, 4 and 24 hours (Hrs). 15μg of cytosolic protein (4% of total fraction) and 15μg of mitochondrial protein (25% of total fraction) were loaded. **(J)** Mitochondria isolated from *Dele1*^a/+^ cardiomyocytes treated with or without Oli were resuspended in isotonic buffer and treated with protease K (ProK). **(K-N)** Representative immunoblots of total lysates (K) and cytosolic and mitochondrial fractions (L-N) from neonatal cardiomyocytes isolated from *Dele1*^a/+^ mice and treated for 24 hours with or without MitoBloCK-10 (MB10), antimycin A (Anti A), or thapsigargin (TG). For fractionation, 20 μg of cytosolic protein (5% of the total fraction) and 15 μg of mitochondrial protein (25% of the total fraction) were loaded. GAPDH serves as a loading control for total protein and cytosolic fraction. TIM22 or MIC10 serves as loading controls of mitochondrial fraction. n=3 independent biological replicates.

Our results from *in vivo* models of mitochondrial cardiomyopathy suggest that DELE1-XS appears during mitoISR. To determine whether DELE1-XS is also produced during mitoISR *in vitro*, we used chemical mitochondrial stressors to activate mitoISR in neonatal cardiomyocytes isolated from DELE1-ALFA knock-in mice. *In vitro*, we again observed that mitoISR activation did not correlate with an increase in DELE1-S, but was accompanied by the appearance of DELE1-XS. As shown in Fig 2E and Fig S2E, during carbonyl cyanide-p trifluoromethoxyphenylhydrazone (FCCP)-induced mitoISR, the levels of both DELE1-L and DELE1-S decrease, compared with controls. However, a DELE1-XS band appeared in the cytosol after FCCP treatment but not in mock-treated cells or in wild-type cardiomyocytes lacking the DELE1-ALFA knock-in allele (Fig 2F). During Oligomycin-induced mitoISR, levels of DELE1-S were comparable to controls at 1 hour, when mitoISR was already activated, but increased at 4 and 24 hours (Figs 2G and S2F). In contrast, as early as 1 hour after Oligomycin treatment (Fig 2H) and consistently at 4 hours (Fig S2G), a substantial amount of DELE1-XS appeared in the cytosol, and was also detectable in the mitochondrial fraction. There was a time-dependent increase in DELE1-XS in the cytosol during Oligomycin-induced mitoISR, at 1, 4, and 24 hours (Figs 2I and S2H). Given that DELE1-XS was consistently observed in the mitochondrial fraction under different mitochondrial stress inducers, although at much lower levels than in the cytosolic fraction, we sought to determine whether DELE1-XS is also present inside mitochondria. Our results showed that proteinase K digested DELE1-XS in intact mitochondria suspended in isotonic buffer, suggesting that DELE1-XS is located outside mitochondria or associated with the OMM (Fig 2J). Similarly, in Antimycin– and MB10-induced mitoISR, DELE1-S levels were not altered in total protein (Fig 2K), and DELE1-XS appeared in the cytosol (Figs 2L-M). Importantly, thapsigargin (TG), an endoplasmic reticulum (ER) stress inducer^15^, did not alter DELE1-S levels or induce DELE1-XS (Figs 2K, 2N). These results led us to refine how DELE1 isoforms are regulated in response to mitoISR. In contrast to previous publications^10,11^, activation of mitoISR does not correlate with increases in the DELE1-S isoform. However, a previously undescribed DELE1-XS isoform, smaller than DELE1-S, appears during mitoISR, accumulates in a time-dependent manner, and localizes mainly to the cytosol.

In the published working model^10,11^, OMA1 is proposed as the protease that cleaves DELE1 to produce DELE1-S, which translocates to the cytosol and activates mitoISR. This model is supported by findings that OMA1 knockdown markedly diminishes DELE1-S production at baseline and under mitoISR, and abolishes Oligomycin-induced ATF4 expression in HEK293 cells^10,11^. Although our results reveal that DELE1-S does not consistently increase across different mitoISR inducers, it is of great interest to determine whether DELE1-S or the newly identified DELE1-XS is dependent on the presence of OMA1 *in vivo*. To address this, we generated *Oma1* global knockout (KO) mice (Fig S3A). Western blot analyses showed the absence of OMA1 protein and of the cleaved forms of OPA1, a well-known substrate of OMA1, in *Oma1* KO cardiac tissues, validating the deletion of OMA1 (Fig S3B). We next crossed *Oma1* KO mice with *Taz* cKO or *Tfam* cKO mice carrying the DELE1-ALFA knock-in allele. Our western blot analyses showed that the presence and amount of DELE1-S were not affected by deletion of OMA1 in either Cre-negative control or *Taz* cKO hearts at 2 months of age (Figs 3A and S3C). However, DELE1-L was increased in hearts of *Taz* cKO; *Oma1* KO double mutants compared with *Taz* cKO hearts (Figs 3A and S3C). Notably, deletion of OMA1 abolished the production of DELE1-XS in *Taz* cKO hearts (Fig 3B). Consistent with our findings in Figure 2C, both DELE1-L and DELE1-S were increased in *Tfam* cKO hearts, accompanied by mitoISR activation at E16.5. Deletion of OMA1 did not affect DELE1-L or DELE1-S in Cre-negative controls (Fig 3C and Fig S3D). In the hearts of *Tfam* cKO; *Oma1* KO double mutants, DELE1-S was decreased compared with *Tfam* cKO hearts (Figs 3C and S3D). DELE1-L levels were further increased in hearts of *Tfam* cKO; *Oma1* KO double mutants, compared with *Tfam* cKO mice (Figs 3C and S3D). Similar to our observation in *Taz* cKO hearts, deletion of OMA1 abolished the appearance of DELE1-XS, which accumulated in the cytosol of *Tfam* cKO hearts (Fig 3D).

**Figure 3.**
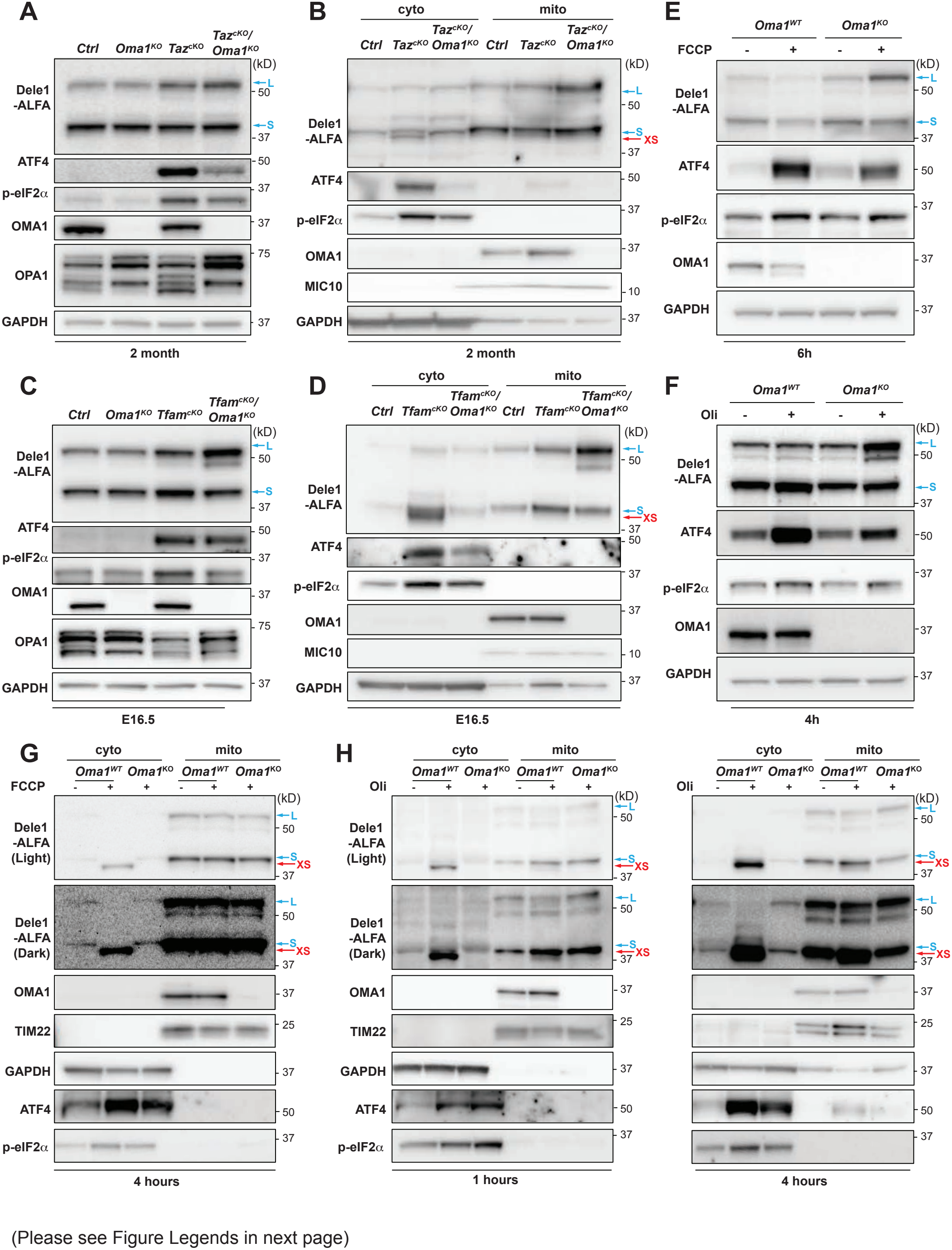
The production of DELE1-XS during mitoISR depends on OMA1 *in vivo* and *in vitro*. **(A)** Representative immunoblots of total heart lysates from *Dele1*^a/+^; *Oma1*^+/+^; *Taz*^Ctrl^ (Ctrl), *Dele1*^a/+^; *Oma1*^-/-^; *Taz*^Ctrl^ (*Oma1*^KO^), *Dele1*^a/+^; *Oma1*^+/+^; *Taz*^cKO^ (*Taz*^cKO^) and *Dele1*^a/+^; *Oma1*^-/-^; *Taz*^cKO^ (*Taz*^cKO^/*Oma1*^KO^) at 2 months of age. **(B)** Representative immunoblots of cytosolic and mitochondrial fractions from Ctrl, *Taz*^cKO^, *Taz*^cKO^/*Oma1*^KO^ hearts at 2 months of age. 40μg of cytosolic protein (6% of total fraction) and 20μg of mitochondrial protein (15% of total fraction) were loaded, respectively. **(C)** Representative immunoblots of total heart lysates from *Dele1*^a/+^; *Oma1*^+/+^; *Tfam*^Ctrl^ (Ctrl), *Dele1*^a/+^; *Oma1*^-/-^; *Tfam*^Ctrl^ (*Oma1*^KO^), *Dele1*^a/+^; *Oma1*^+/+^; *Tfam*^cKO^ (*Tfam*^cKO^) and *Dele1*^a/+^; *Oma1*^-/-^; *Tfam*^cKO^ (*Tfam*^cKO^/*Oma1*^KO^) at embryonic day (E) 16.5. **(D)** Representative immunoblots of cytosolic and mitochondrial fractions from Ctrl, *Oma1*^KO^, *Tfam*^cKO^ and *Tfam*^cKO^/*Oma1*^KO^ hearts at E16.5. 20μg of cytosolic protein (10% of total fraction) and 2μg of mitochondrial protein (6% of total fraction) were loaded, respectively. **(E-F)** Representative immunoblots of total lysates from neonatal cardiomyocytes isolated from *Dele1*^a/+^; *Oma1*^+/+^ (*Oma1*^WT^) or *Dele1*^a/+^; *Oma1*^-/-^ (*Oma1*^KO^) mice and treated with FCCP for 6 hours (E) or Oligomycin (Oli) for 4 hours (F). **(G-H)** Representative immunoblots of cytosolic and mitochondrial fractions isolated from *Oma1*^WT^ or *Oma1*^KO^ cardiomyocytes treated with FCCP for 4 hours **(G)** or Oli for 1 hour or 4 hours (H). 40μg of cytosolic protein (10% of total fraction) and 15μg of mitochondrial protein (25% of total fraction) were loaded, respectively. GAPDH serves as a loading control for total protein and cytosolic fraction. TIM22 or MIC10 serves as loading controls of mitochondrial fraction. n=3 independent biological replicates.

To examine whether deletion of OMA1 affects DELE1 isoforms *in vitro*, we isolated neonatal cardiomyocytes from *Oma1* KO and control mice carrying the DELE1-ALFA knock-in allele. During FCCP-induced mitoISR, DELE1-S levels were comparable between *Oma1* KO and control cardiomyocytes after 6 hours of stimulation (Figs 3E and S3E). The increase in DELE1-S at 4 and 24 hours of Oligomycin treatment was abolished by deletion of OMA1 (Figs 3F, S3F-H). We also observed that deletion of OMA1 increased the DELE1-L isoform in FCCP– or Oligomycin-treated cardiomyocytes (Figs 3E-F and S3E-H). Consistent with our findings in *Taz* cKO and *Tfam* cKO hearts, appearance of the mitoISR-specific DELE1-XS induced by FCCP and Oligomycin was completely abolished by deletion of OMA1 in cardiomyocytes (Figs 3G-H). These results strongly suggest that OMA1 is required for the production of DELE1-XS, but not DELE1-S, during mitoISR, both *in vivo* and *in vitro*. Notably, our results revealed that deletion of OMA1 partially decreased mitoISR both *in vivo* (Figs 3A-D and S3C-D) and *in vitro* (Figs 3E-H and S3E-H), suggesting that DELE1-XS may contribute to the extent of mitoISR activation.

To determine whether DELE1-XS is produced during mitoISR in other cell types, we overexpressed C-terminal ALFA-tagged DELE1 in wild-type and *OMA1* KO HEK293 or mouse embryonic fibroblasts (MEFs). As shown in Figure 4A-B, DELE1-XS was detected in wild-type HEK293 and MEF cells at 4 hours of Oligomycin treatment, and its appearance abolished in *OMA1* KO HEK293 and MEF cells (Fig 4A-B). Notably, overexpression of DELE1 led to the appearance of DELE1-XS at baseline in HEK293 cells, and Oligomycin further increased it, possibly reflecting a stress response to high-level overexpression of an exogenous protein (Fig 4A). To confirm that DELE1-XS is not an artifact of ALFA-tagged expression, we overexpressed C-terminal FLAG-tagged DELE1 in wild-type and *Oma1* KO MEF cells. DELE1-XS was induced during mitoISR in wild-type MEF cells overexpressing FLAG-tagged DELE1, and abolished in *Oma1* KO MEF cells (Fig 4C). These results solidified that DELE1-XS is produced specifically in response to mitochondrial stress across different cell types.

**Figure 4.**
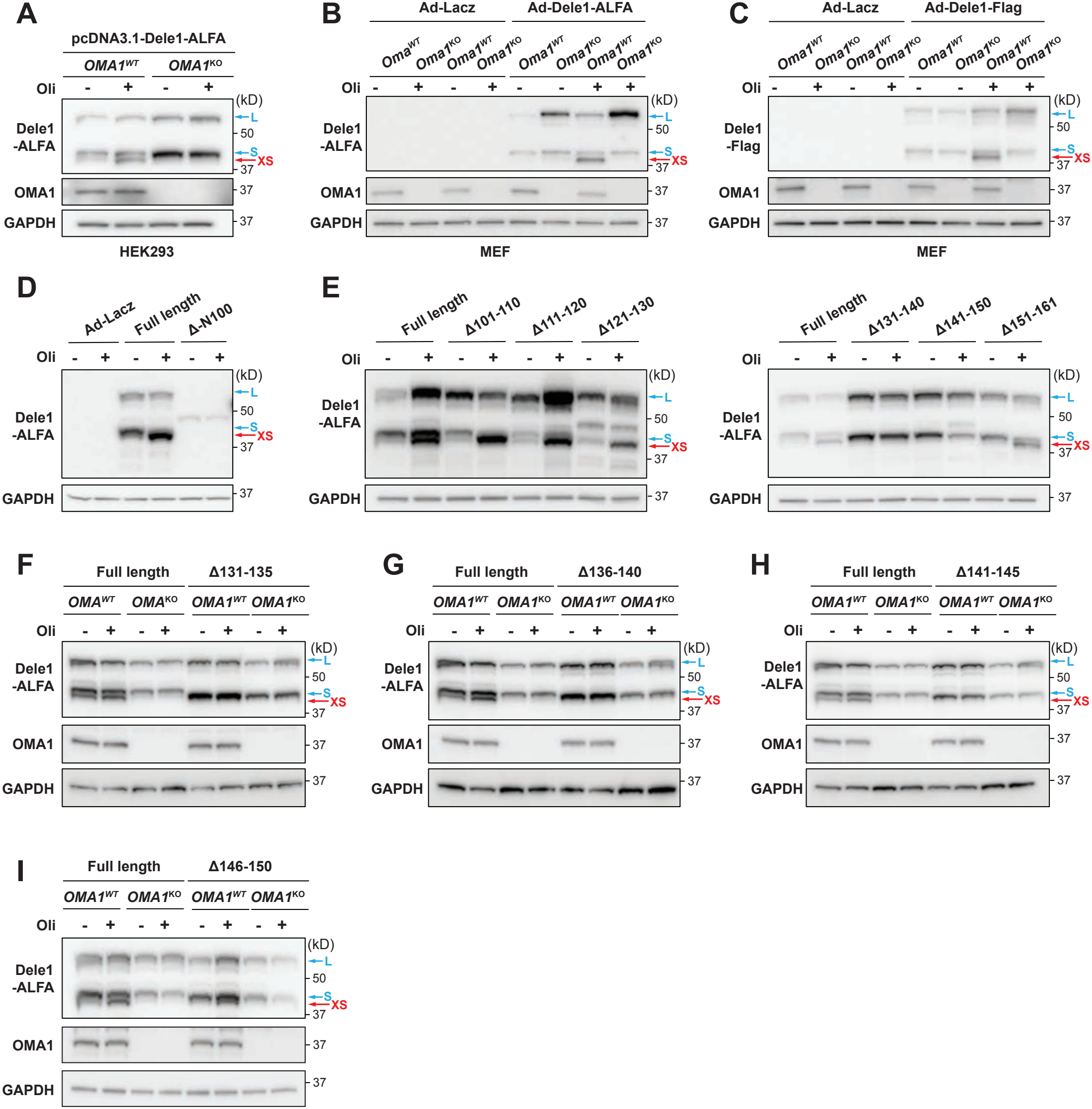
DELE1 residues 131-145 are required for OMA1-dependent DELE1-XS production. **(A)** Representative immunoblots of *OMA1* WT (*OMA1*^WT^) or *OMA1* knockout (*OMA1*^KO^) HEK293 cells overexpressing C-terminally ALFA-tagged DELE1 (DELE1-ALFA). **(B-C)** Representative immunoblots of mouse embryonic fibroblasts (MEF) isolated from *Oma1* wild-type (*Oma1*^WT^) or *Oma1* KO (*Oma1*^KO^) overexpressing C-terminally ALFA-(B) or Flag-(C) tagged DELE1. **(D)** Representative immunoblots of wild-type neonatal cardiomyocytes overexpressing empty vector, full length (FL) DELE1-ALFA, or DELE-ALFA deleting the first 100 residues (Δ-N100). **(E)** Representative immunoblots of wild-type neonatal cardiomyocytes overexpressing FL DELE1-ALFA, or DELE1-ALFA truncated by deletion of residues 101-110, 111-120, 121-130, 131-140, 141-150, or 151-160. **(F-I)** Representative immunoblots of HEK293 from *OMA1*^WT^ or *OMA1*^KO^ overexpressing FL DELE1-ALFA, or DELE-ALFA truncated by deletion of residues 131-135 (F), 136-140 (G), 141-145 (H) or AA 146-150 (I).

The proposed OMA1 cleavage site for producing DELE1-S is at a conserved histidine residue at amino acid 142 of human DELE1, corresponding to amino acid 141 in mouse Dele1. However, deletion of nine-amino-acid stretches between amino acids 73 and 149 failed to abolish appearance of the DELE1-S isoform^10^. To investigate the sequences required for producing DELE1-XS during mitoISR, we generated a series of constructs expressing truncated DELE1 proteins. As shown in Figure 4D, deletion of the first 100 amino acids, which contain the putative mitochondrial targeting sequence (MTS), abolished appearance of both DELE1-S and DELE1-XS, suggesting that mitochondrial localization is required for the production of both DELE1-S and DELE1-XS isoforms. We next tested whether any of the ten-amino-acid deletions spanning amino acids 101 to 161 abolished DELE1-XS during mitoISR. Interestingly, DELE1-XS was abolished in constructs lacking amino acids 131-140 or 141-150 but was preserved in the other constructs (Fig 4E). We further narrowed this down to five-amino-acid deletions between amino acids 131 and 150 (Fig 5F-I). We used OMA1 KO HEK 293 cells as a control, in which DELE1-XS is abolished. DELE1-XS was abolished in constructs lacking any five-amino-acid stretch between amino acids 131 and 145 (Fig 4F-H) but was preserved in constructs lacking amino acids 146-150 (Fig 4I), suggesting that amino acids 131 to 145 are required for the production of DELE1-XS during mitoISR.

## Discussion

In this study, using DELE1-ALFA knock-in mice that endogenously express C-terminally ALFA-tagged DELE1, we identified a novel DELE1-XS isoform that is smaller than and distinct from the previously reported DELE1-S and appears specifically in response to mitoISR. This mitoISR-specific DELE1-XS was validated in both *in vivo* and *in vitro* models of mitochondrial stress, for endogenous and overexpressed DELE1, in multiple cell types, and with both ALFA and FLAG tags. Previous publications^10,11^ reported that DELE1-S increases specifically during mitoISR, whereas our results revealed that the amount of DELE1-S does not correlate with mitoISR activation. Because the molecular weights of DELE1-S and DELE1-XS are very close, the two bands may not have been resolved in previous studies if the gels were not run long enough, especially when a large tag, such as the 27 kDa mClover^10^, was fused to DELE1. Notably, previous work reported HEK293, Hela, and HAP1 knock-in cell lines expressing endogenous DELE1 fused to a C-terminal HA^6,33,34,37,49^ or ALFA^33^ tag. However, the observed DELE1-L and DELE1-S bands from these two cell lines migrated at approximately 65 and 50 kDa, which differ from the predicted sizes of 51.5 and 40.3 kDa, and control cells without tags were not used to demonstrate the specificity of the detected bands^11,33,34,37^. In addition, our data showed that DELE1-XS increased in a time-dependent manner in cultured cells and accumulated substantially in the cytosol. It is possible that the large amount of DELE1-XS during prolonged mitoISR makes it difficult to distinguish from DELE1-S, which is relatively less abundant and has a very close molecular weight.

Our results support the previous finding that OMA1 regulates the cleavage of DELE1 and subsequently contributes to mitoISR activation^10,11^. Our new finding is that the OMA1-dependent, mitoISR-responsive DELE1 isoform is DELE1-XS, rather than the previously reported DELE1-S. We found that loss of OMA1 does not affect production of DELE1-S, suggesting that another, as yet unidentified protease or mechanism is responsible for production of DELE1-S. We also observed that DELE1-L levels increased after deletion of OMA1 during mitoISR, implying that the uncleaved form of DELE1 accumulated. Importantly, deletion of OMA1 resulted in absence of DELE1-XS and attenuated the extent of mitoISR, suggesting that DELE1-XS contributes to mitoISR activation. Given that deletion of DELE1 abolishes mitoISR activation^8,13,14^, our observation that deletion of OMA1 only partially reduces mitoISR suggests that OMA1 contributes to, but does not fully account for, mitoISR activation. These results also imply that DELE1 mediates mitoISR through an additional OMA1-independent mechanism that involves the DELE1-S and/or DELE1-L.

Taken together, our work revises the paradigm of OMA1-mediated DELE1 processing during mitoISR, demonstrating that mitochondrial stress leads to an OMA1-dependent, cytosol-enriched DELE1-XS isoform that is distinct from the pre-existing baseline forms DELE1-L and DELE1-S. Given the substantial pathophysiological impact of DELE1-mediated mitoISR in multiple diseases, manipulating DELE1-mediated mitoISR has become an attractive approach for treating mitochondrial disease and a broad range of diseases associated with mitochondrial dysfunction. Our results suggest that, when evaluating mitochondrial stress and when designing strategies to target the mitoISR-responsive DELE1 isoform, attention should shift to DELE1-XS.

## Acknowledgment

XF is supported by National Institutes of Health (NIH) and American Heart Association (AHA) grants. WW is supported by a postdoc fellowship award from the AHA (24POST1195209). YH is supported by UCSD Summer Research fellowship (URS Eureka award). ABG is supported by R21AG104288. SME is supported by R35HL144984 and AHA 24TPA1288908.

## Author contributions

WW, ES, HH, YH, and SR performed the experiments; WW and XF designed the research; WW, ABG, SME, and XF analyzed the data and contributed to data interpretation; WW, ABG, SME, and XF wrote the manuscript.

## Supplemental information

Document S1. Figures S1–S3, Table S1-S2

## Figure legend

**Figure S1.** (Relative to Figure 1) Generation and validation of a knock-in mouse model expressing the endogenous C-terminal ALFA-tagged DELE1. (**A**) Evaluation of commercially available DELE1 antibodies by immunoblotting of heart lysates or cardiomyocytes (CMs) from wild-type (WT) or DELE1 knockout (*Dele1*^KO^) mice. **(B)** Quantification of the ratio of DELE1 long isoform (L) to short isoform (S) in total protein (total), cytosolic (Cyto), or mitochondrial fraction (Mito) from *Dele1*^a/+^ mice. **(C)** Quantification of DELE1-L and DELE1-S protein levels in intact mitochondria in isotonic buffer (Isoto) or after osmotic swelling in hypotonic buffer (Hypo), with or without proteinase K (ProK) digestion. DELE1 isoform levels were normalized to the mitochondrial matrix protein TFAM. Data are represented as mean ± SEM; *P<0.05, by one-way ANOVA.

**Figure S2.** (Relative to Figure 2) The appearance of a newly identified DELE1 extra short isoform (DELE1-XS), but not the short isoform (DELE1-S), correlates with mitoISR activation. (**A-B**) Representative immunoblots (A) and quantification analysis (B) of heart lysates from *Dele1*^+/+^; *Taz*^F/Y^; *Xmlc2*-Cre negative control (Ctrl), *Dele1*^a/a^; Ctrl, *Dele1*^+/+^; *Taz*^F/Y^; *Xmlc2*-Cre positive (*Taz*^cKO^) and *Dele1*^a/a^; *Taz*^cKO^ mice at 2 months of age. GAPDH serves as a loading control**. (C-F)** Quantification of DELE1-L, –S and the sum of DELE1-L and DELE1-S protein levels for the Western blot analysis shown in Fig 2A (C), Fig 2C (D), Fig 2E (E), and Fig 2G (F). **(G)** Representative immunoblots of cytosolic and mitochondrial fractions from *Dele1*^a/+^ neonatal cardiomyocytes treated with or without Oli for 4 hours. 15μg of cytosolic protein (4% of total fraction) and 15μg of mitochondrial protein (25% of total fraction) were loaded. **(H)** Quantification of the cytosolic DELE1-XS protein levels shown in Fig 2I. Data represented as mean ± SEM. *p < 0.05, **p < 0.01, ***p < 0.001, and ****p < 0.0001, by two-tailed Student’s t test or one-way ANOVA.

**Figure S3.** (Relative to Figure 3) The production of DELE1-XS during mitoISR depends on OMA1 *in vivo* and *in vitro*. (**A**) Schematic of *Oma1* knockout (KO) allele. **(B)** Representative immunoblots of heart lysates from *Oma1*^+/+^, *Oma1*^+/-^ and *Oma1*^-/-^ mice. Arrow indicates the band of Oma1. Asterisks indicate the non-specific bands. Bands a-e correspond to OPA1 isoforms. Bands c and e are previously demonstrated to be OMA1-dependent. **(C-F)** Quantification of the DELE1-L, –S, ATF4 and p-eIF2α protein levels for the Western blot analysis shown in Fig 3A (C), Fig 3C (D), Fig 3E (E), Fig 3F (F). **(G-H)** Representative immunoblots (G) and quantification (H) of total lysates from neonatal cardiomyocytes isolated from *Dele1*^a/+^; *Oma1*^+/+^ (*Oma1*^WT^) or *Dele1*^a/+^; *Oma1*^-/-^ (*Oma1*^KO^) mice and treated with Oligomycin (Oli) for 24 hours. Data represented as mean ± SEM. *p < 0.05, **p < 0.01, ***p < 0.001, and ****p < 0.0001 by one-way ANOVA.

## STAR Methods

### Mouse models

The DELE1-ALFA knock-in allele was generated using the CRISPR/Cas9 system, in which the coding sequences for two glycine linkers and an ALFA tag were inserted into the last codon of the C-terminal of *Dele1*. Taz cardiomyocyte-specific knockout (cKO) mice were generated by crossing *Taz* floxed mice with *Xmlc2*-Cre mice, as previously described^51^. *Tfam* floxed mice (strain #026123) were purchased from The Jackson Laboratory and used for generating *Tfam* cKO mice by crossing with *Myh6*-Cre mice^53^. *Oma1* null allele was generating using CRISPR/Cas9 system, in which exon 3 was ablated. DELE1-ALFA knock-in mice were crossed with *Taz* cKO or *Tfam* cKO mice to generate the *Dele1*^a/+^; *Taz*^cKO^ or *Dele1*^a/+^; *Tfam*^cKO^ mice and the Cre negative controls. *Oma1*^+/-^ mice were crossed with *Dele1*^a/+^; *Taz*^cKO^ or *Dele1*^a/+^; *Tfam*^cKO^ mice to generate triple mutants. C57BL/6N breeder mice (strain code: 027) were purchased from Charles River Laboratories. PCR primer sequences used for genotyping are listed in Supplemental Table1. All mouse protocols were approved by the Institutional Animal Care and Use Committee.

### Cells, plasmids, adenoviral vectors, and treatment conditions

Neonatal mice cardiomyocyte (NMCMs) were isolated from postnatal day (P)1-P3 mice with desired genotypes using Neonatal Cardiomyocytes Isolation System (Worthington Cat# LK003303) as previously described^54^ and maintained in Dulbecco’s Modified Eagle Medium (DMEM; Thermo Fisher Scientific) and Medium 100 (M199; Sigma-Aldrich, M4530) at a ratio of 3:1 supplemented with, HEPES (Sigma-Aldrich), 10% horse serum, 5% FBS, 100 U/ml penicillin, and 100 μg/ml streptomycin. Primary mouse embryonic fibroblasts (MEFs) were isolated as previously described^55^. *OMA1* KO HEK293 were generated by CRISPR/Cas9 technology^56^. HEK293 cells and MEF cells were cultured in DMEM supplemented with 10% FBS, 100 U/ml penicillin, and 100 μg/ml streptomycin. HEK293 cells were plated 24hours before transfection with the indicated constructs using Lipofectamine 3000 (Thermo Fisher, L3000008). MEF cells and NMCMs were plated on 12-well plates and infected with adenovirus at multiplicity of infection (MOI) of 50. At 16 hours post-infection, cells were treated with the indicated compound. For the time course experiments, the culture medium was replaced at 16h post-infection, and cells were then exposed to the indicated drugs the following day for 1, 2, 4, or 6 h. Mouse full-length or truncated Dele1 with a C-terminal ALFA tag was cloned into the pcDNA3.1 vector. Adenoviruses expressing lacZ, C-terminal FLAG-tagged full-length mouse DELE1, or C-terminal ALFA-tagged full-length or truncated mouse DELE1 were constructed by Welgen Inc. as previously described^54^. Oligomycin A (Oligomycin, Millipore sigma, 75351), Carbonyl cyanide-p-trifluoromethoxyphenylhydrazone (FCCP, Sigma-Aldrich, C2920), MitoBloCK-10 (MB10, Fisher Scientific, 50-208-0081), and Antimycin A (Antimycin, Sigma-Aldrich, A8674) were dissolved in dimethyl sulfoxide (DMSO) to prepare stock solutions and diluted to final concentrations of 10 μM Oligomycin, 7.5 μM FCCP, 10 μM MB10, and 10 μM Antimycin. For all treatments, compounds were diluted 1:1000 in culture medium prior to use. Control treatments used an equivalent 1:1000 dilution of DMSO in culture medium.

### Protein isolation and Western blot analysis

Total protein extracts were prepared as previously described^54^. Briefly, grounded heart tissue, cultured NMCMs, MEFs, or HEK293 cells were lysed in urea buffer containing 8M urea, 2M thiourea, 3% SDS, 75mM DTT, 0.03% bromophenol blue, and 50mM Tris-HCl (pH6.8). Proteins were then resolved on Bolt™ Bis-Tris Plus Mini Protein Gels, 4-12% (Life Technologies, Thermo Fisher Scientific, NW04127BOX) for 1 hour at 90 V. To sperate DELE1-S and DELE1-XS, proteins were resolved on Bolt™ Bis-Tris Plus Mini Protein Gels, 12% (Life Technologies, Thermo Fisher Scientific, NW00120BOX) for 4 hours at 90 V. Proteins were transferred onto PVDF membranes (Bio-Rad) at 4°C overnight. Membranes were blocked for 1 hour with 5% non-fat mike in 0.1% Tween20 (TBST), then incubated overnight at 4°C with indicated primary antibodies diluted in TBST containing 5% nonfat dry milk. Second day, after washing, membranes were incubated with the appropriate HRP-conjugated secondary antibodies (Dako, 1:3000) for 1h at room temperature. Bands were detect using enhanced chemiluminescence reagent (Bio-Rad). Primary antibodies are listed in Supplemental Table 2.

### Isolation of cytosolic and mitochondrial proteins

Adult mouse hearts were rapidly excised, minced, and homogenized in ice-cold mitochondrial isolation buffer containing 70mM sucrose, 210 mM mannitol, 5 mM HEPES, 1 mM EGTA. Cardiac tissue was homogenized using polytron homogenizer at 11000 rpm for 3 s, followed by four manual stokes with a glass Potter-Elvehjem tissue grinder. The homogenate was centrifuged at 600 x g for 5 min at 4°C for three times to remove nuclei and tissue debris. The cleared supernatant was centrifuged at 6000 x g for 30 min at 4°C to pellet mitochondria. The mitochondria pellet was washed twice with mitochondria isolation buffer. The supernatant from the initial 6000 x g centrifugation was further centrifuged at 20,000 x g for 20 min at 4°C and the resulting supernatant was collected as cytosolic fraction. Protein concentrations were determined using the Braford assay. For cultured cells, cells resuspended in ice-cold mitochondrial isolation buffer and homogenized using four manual strokes with a glass Potter-Elvehjem tissue grinder, without polytron homogenization. Subsequent fraction steps were performed as described above. SDS sample buffer mixed with reducing reagent was added, and samples were heated at 95°C for 5min before western blot analysis as described above.

### Proteinase K protection assays

The proteinase K protection assays were performed as previously described^33^. Briefly, following the centrifugation at 6000 x g, mitochondrial pellets were resuspended in SEM buffer containing 10mM MOPS-Tris, pH 7.2, 250mM sucrose and 1mM EDTA, hypotonic EM buffer containing 10mM MOPS-Tris, pH 7.2, and 1mM EDTA, or 0.5% Triton X-100 buffer in SEM and incubated on ice for 10 min. Proteinase K (Sigma-Aldrich, P6556) was added to a final concentration of 50μg/mL, and samples were incubated on ice for additional 10 min. Digestion was terminated by adding phenylmethylsulphonyl fluoride for 20min incubation on ice. SDS sample buffer mixed with reducing reagent was added, and samples were heated at 95°C for 5min before western blot analysis as described above.

## Data availability

The data, analytical methods, and study materials that support the findings of this study will be available to other researchers from the corresponding authors on reasonable request.

