## Supplemental information for "Reassessment of OMA1-Dependent DELE1 Cleavage during the Mitochondrial Stress Response"

* Correspondence to Xi Fang, PhD, Department of Medicine, University of California San Diego, 9500 Gilman Dr., Mail Code 0613-C, La Jolla, CA 92093. E-mail: xifang@ucsd.edu. Phone: 858-822-4276.


**Figures S1–S3**

**Table S1-S2**

### Figure S1

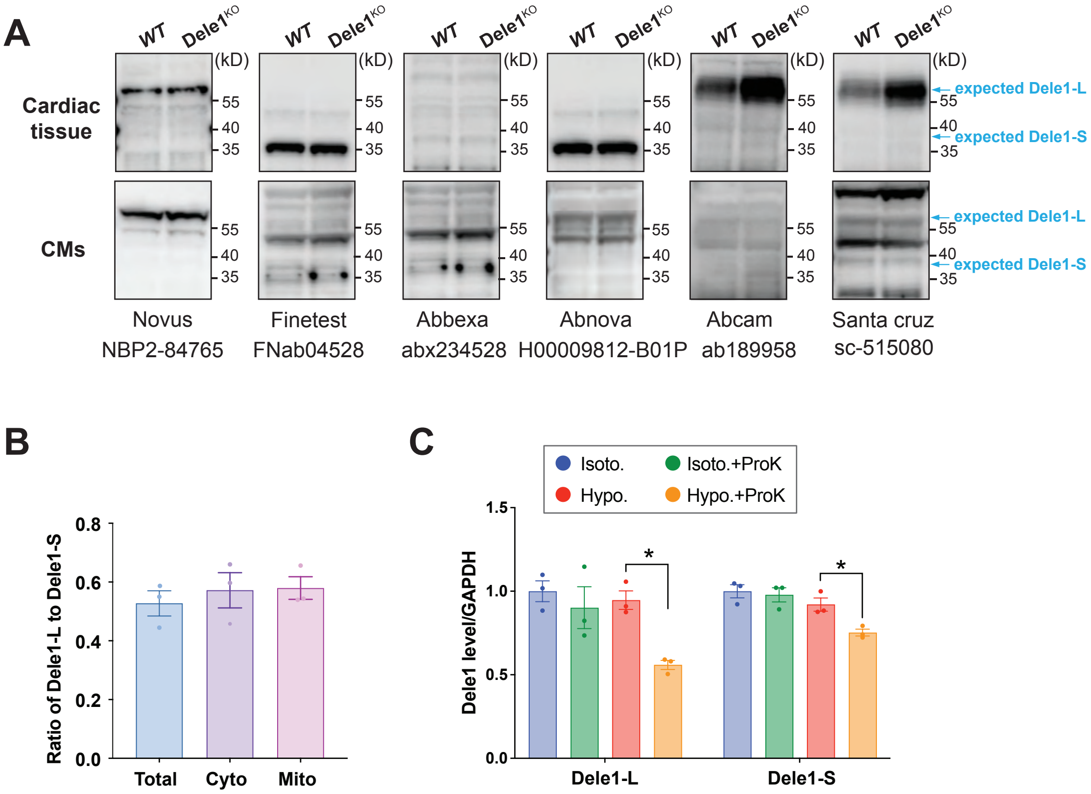


**Figure S1. (Relative to Figure 1) Generation and validation of a knock-in mouse model expressing the endogenous C-terminal ALFA-tagged DELE1. (A)** Evaluation of commercially available DELE1 antibodies by immunoblotting of heart lysates or cardiomyocytes (CMs) from wild-type (WT) or DELE1 knockout ($Dele1^{KO}$) mice. **(B)** Quantification of the ratio of DELE1 long isoform (L) to short isoform (S) in total protein (total), cytosolic (Cyto), or mitochondrial fraction (Mito) from $Dele1^{a/+}$ mice. **(C)** Quantification of DELE1-L and DELE1-S protein levels in intact mitochondria in isotonic buffer (Isoto) or after osmotic swelling in hypotonic buffer (Hypo), with or without proteinase K (ProK) digestion. DELE1 isoform levels were normalized to the mitochondrial matrix protein TFAM. Data are represented as mean ± SEM; $*P<0.05$, by one-way ANOVA.

### Figure S2

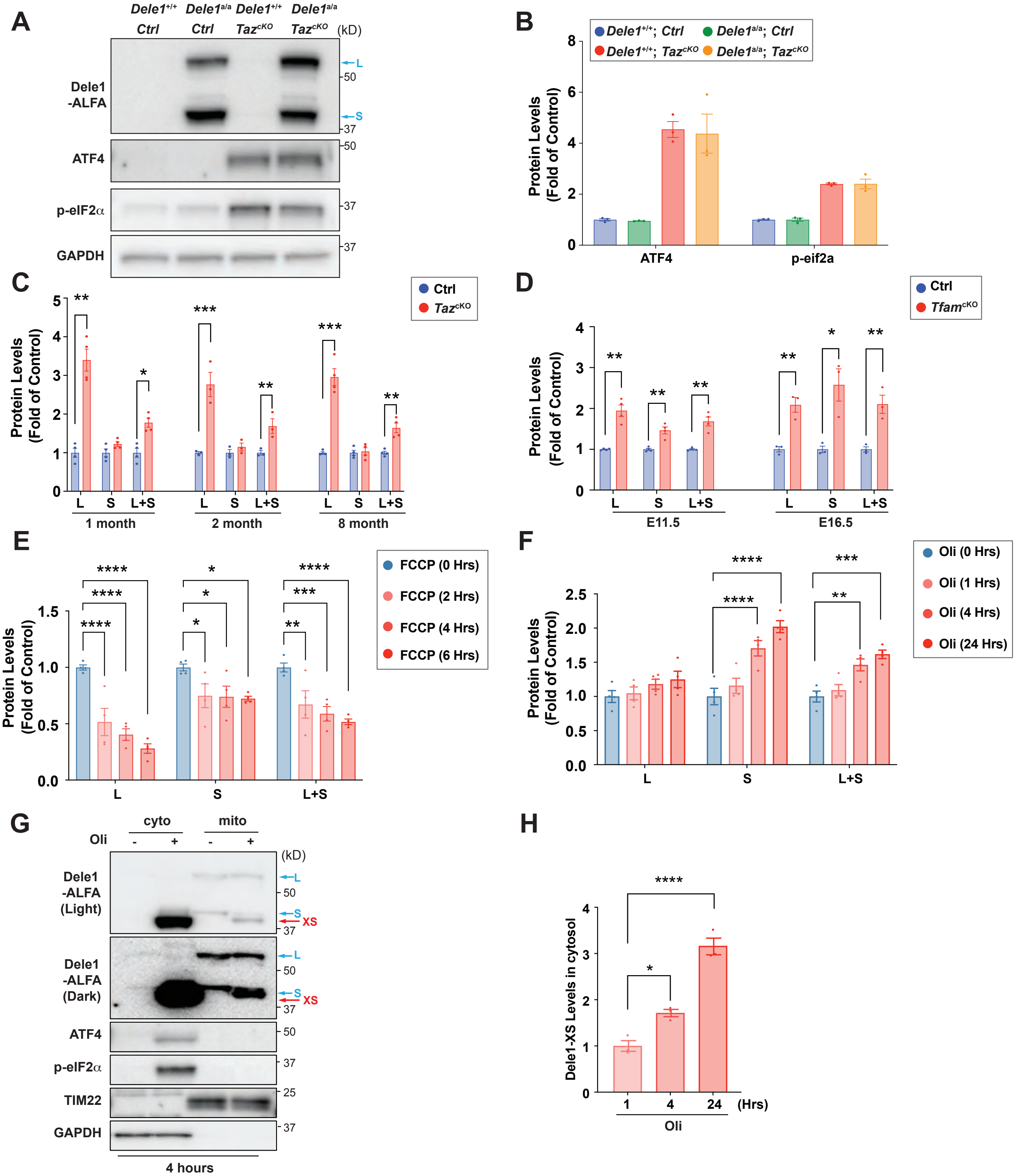


**Figure S2. (Relative to Figure 2) The appearance of a newly identified DELE1 extra short isoform (DELE1-XS), but not the short isoform (DELE1-S), correlates with mitoISR activation. (A-B)** Representative immunoblots (A) and quantification analysis (B) of heart lysates from $Dele1^{+/+}$; $Taz^{F/Y}$; *Xmlc2-Cre* negative control (Ctrl), $Dele1^{a/a}$; Ctrl, $Dele1^{+/+}$; $Taz^{F/Y}$; *Xmlc2*-Cre positive ($Taz^{cKO}$) and $Dele1^{a/a}$; $Taz^{cKO}$ mice at 2 months of age. GAPDH serves as a loading control. **(C-F)** Quantification of DELE1-L, -S and the sum of DELE1-L and DELE1-S protein levels for the Western blot analysis shown in Fig 2A (C), Fig 2C (D), Fig 2E (E), and Fig 2G (F). **(G)** Representative immunoblots of cytosolic and mitochondrial fractions from Dele1a/+ neonatal cardiomyocytes treated with or without Oli for 4 hours. 15μg of cytosolic protein (4% of total fraction) and 15μg of mitochondrial protein (25% of total fraction) were loaded. **(H)** Quantification of the cytosolic DELE1-XS protein levels shown in Fig 2I. Data represented as mean ± SEM. *$p < 0.05$, **$p < 0.01$, ***$p < 0.001$, and ****$p < 0.0001$, by two-tailed Student’s t test or one-way ANOVA.

### Figure S3

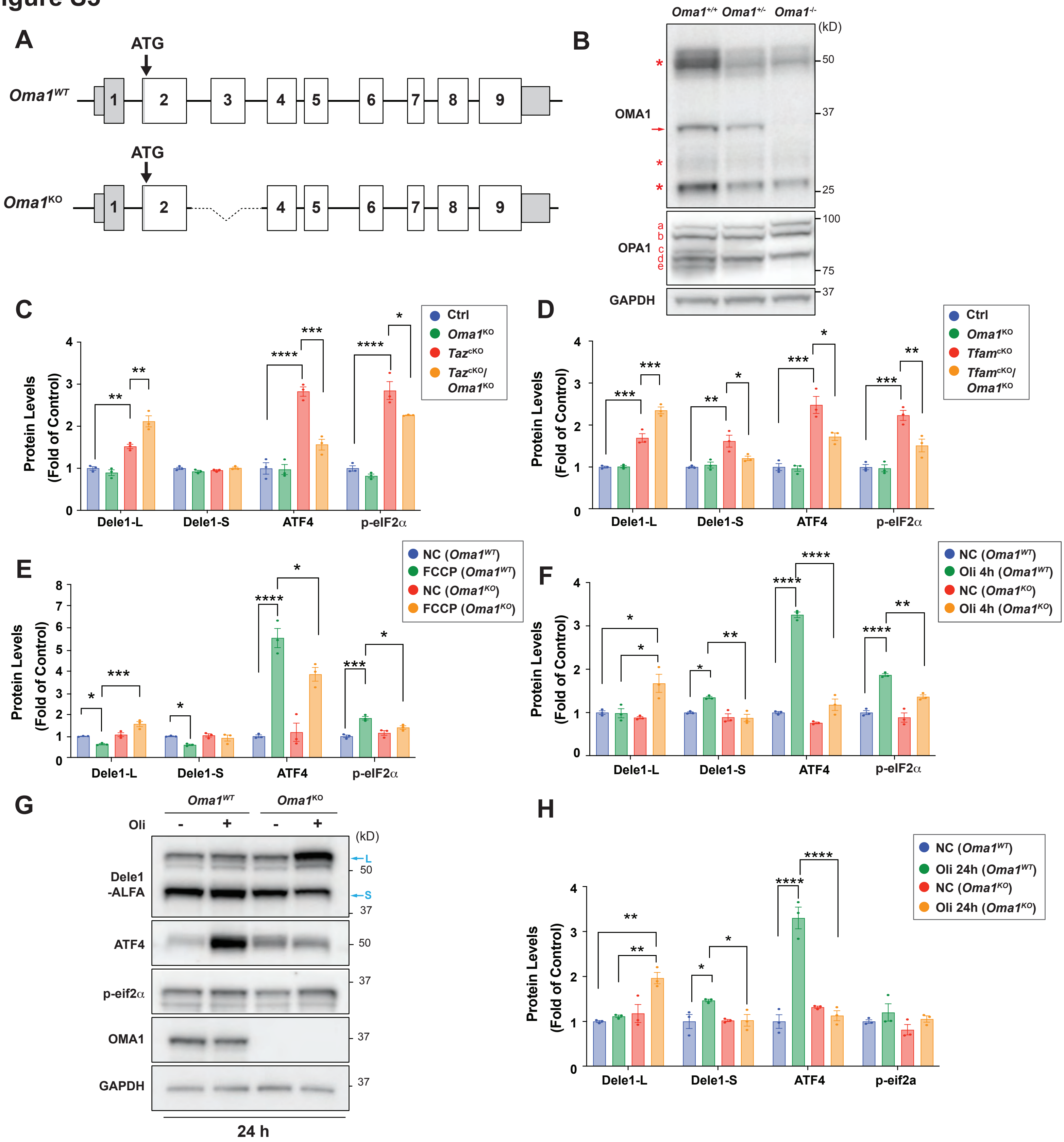



**Figure S3. (Relative to Figure 3) The production of DELE1-XS during mitoISR depends on OMA1 *in vivo* and *in vitro*.** **(A)** Schematic of Oma1 knockout (KO) allele. **(B)** Representative immunoblots of heart lysates from $Oma1^{+/+}$, $Oma1^{+/-}$ and $Oma1^{-/-}$ mice. Arrow indicates the band of Oma1. Asterisks indicate the non-specific bands. Bands a-e correspond to OPA1 isoforms. Bands c and e are previously demonstrated to be OMA1-dependent. **(C-F)** Quantification of the DELE1-L, -S, ATF4 and p-eIF2α protein levels for the Western blot analysis shown in Fig 3A (C), Fig 3C (D), Fig 3E (E), Fig 3F (F). **(G-H)** Representative immunoblots (G) and quantification (H) of total lysates from neonatal cardiomyocytes isolated from $Dele1^{a/+}$; $Oma1^{+/+}$ ($Oma1^{WT}$) or $Dele1^{a/+}$; $Oma1^{-/-}$ ($Oma1^{KO}$) mice and treated with Oligomycin (Oli) for 24 hours. Data represented as mean ± SEM. *$p < 0.05$, **$p < 0.01$, ***$p < 0.001$, and ****$p < 0.0001$ by one-way ANOVA.

**Table S1.** Polymerase chain reaction (PCR) was used to genotype the offspring using the above gene-specific primers (from 5′ to 3′).

| **Primer for genotyping PCR:** | | |
| --- | --- | --- |
| **Allele** | **Forward** | **Reverse** |
| *Taz floxed allele* | GCCTGTTATCCAGCACCATT | CCCTCAACTTCTTAGTGCCTGT |
| *Xmc2vl-Cre* | AGCCATCTTTGGTTCTCTGC | TCCCTGAACATGTCCATCAG |
| *Tfam floxed allele* | TGTGACTGTCCTGGGATCTG | GCCTGAGAGGTAACTGCAATG |
| *Myh6*-Cre | GCCATAGGCTACGGTGTAAAAG | GTTGGTCAATAAGCCCATCATT |
| *Oma1 wild-type allele* | CAGATGGCTTCTGTAACAGCTC | CCTAATCACTATGCGTGTGCTC |
| *Oma1 null allele* | AAAAAGGGAGAAGGGCACAG | TGAGCAGGGCTGCTTATTGT |
| *Dele1-ALFA knockin allele* | CAGCAGGACTATACCATCCTTG | GGGTTGTCTGCAAACTATGG |

**Table S2**. List of Antibodies for Western Blotting

| **Antibody** | **Cat. No** |
| --- | --- |
| ALFA | NanoTag, N1505 |
| FLAG | Sigma-Aldrich, F7425 |
| OMA1 | Santa Cruz, sc-515788 |
| ATF4 (D4B8) | Cell Signaling, #11815 |
| Phospho-eIF2$\alpha$ (Ser51) (D9G8) | Cell Signaling, #3398 |
| OPA1 | BD biosciences, #612606 |
| GAPDH | Santa Cruz, sc-32233 |
| MIC10 | Avia Sys Bio, ARP44801_P050 |
| TIM22 | Proteintech, 14927-1-AP |
| HSPB8 | Abcam, ab151552 |
